# Development of a Novel Ultra Rapid Anticlog (UltRA) Mixer for Low-Shear Passive Mixing of High-Viscosity Fluids and Protein Functionalization of Magnetic Microbeads

**DOI:** 10.64898/2026.11.30.770351

**Authors:** Yaneth Larios Lopez, Jacob Waitkus, Negin Bahadori, FNU Yuqing, Martin Trebbin, Ramakrishna Vasireddi, Sankar Raju Narayanasamy, Ke Du

**Affiliations:** Department of Chemical and Environmental Engineering, University of California, Riverside, 900 University Ave., Riverside, California 92521; Biosciences and Biotechnology Division, Physical and Life Sciences Directorate, Lawrence Livermore National Laboratory, 7000 East Avenue, Livermore, CA 94550, United States; Synchrotron SOLEIL, Saint-Aubin, 91192 Gif-sur-Yvette, France; The State University of New York at Buffalo, Amherst, NY 14260, United States

**Keywords:** microfluidics, passive mixing, 3D printing, protein immobilization, fluid dynamics, chaotic advection, bioconjugation, low-shear mixing

## Abstract

Microfluidic mixers have become an important technology implemented alongside various biological and pharmaceutical fields to produce controlled mixing outputs of small volume fluids under laminar flow conditions. This study presents a passive micromixer, the Ultra Rapid Anticlogging (UltRA) Mixer, fabricated by projection micro-stereolithography, that accelerates mixing in the low Reynolds number regime, where mixing otherwise relies on slow molecular diffusion. The geometry of the proposed platform employs the use of baffle-like features along the flow path to induce helicity and chaotic advection. Mixing of water and glycerol, fully miscible fluids with a viscosity contrast of roughly three orders of magnitude, was quantified by colorimetric image analysis at different flow rates and numbers of baffle pairs. Optimal mixing was obtained at a flow rate of 0.1 mL min⁻¹ with four baffle pairs, corresponding to a residence time of only ∼0.3 s in the baffled channel. Finite-element simulations revealed alternating streamwise helicity at successive baffles, consistent with stretching and folding of the fluid interface, and a scaling analysis was used to estimate the characteristic mixing time. To highlight the UltRA mixer applicability, the capture of Penicillin Binding Proteins (PBP) to magnetic microbeads (MBs) was investigated. Compared with manual pipetting, mixing in the UltRA mixer device increased the capture of a fluorescent antibiotic from 48% to 70%, while exposing the protein to estimated shear rates roughly an order of magnitude below those of pipette aspiration, for less than a second, and without air-liquid interfaces. These results highlight the proposed mixer as a reliable microfluidic mixing asset for a broad range of biochemical applications and research studies.

## 1. Introduction

Microfluidics is the manipulation and control of small volumes of liquid within microscale channels or chambers. Microfluidic systems are increasingly becoming a vital factor in biological, chemical, pharmaceutical, and biomedical applications given their capacity to integrate minute processes that may be difficult to implement on a macroscale level. Such processes include sample preparation, reaction, and detection into a “lab-on-chip” format, offering swift device replication and broader accessibility for small scale research and testing.^1^ The microchannels themselves increase the surface-to-volume ratio, allowing for higher mass transfer between fluids without the usage of large amounts of sample consumption.^2^ Many rapid point-of-care (POC) tests deployed during the COVID-19 pandemic utilized microfluidic technologies for sample diagnostics in clinical settings.^3^ Other applications can be seen in the biosensing industry, where POC diagnostics can be enhanced with the detection of DNAs and proteins using microfluidics, allowing for proper clinical information for the treatment of patients.^4^ Polymer and 3D-printed microfluidic platforms are likewise increasingly used to prepare, deliver and analyze fragile protein samples for structural biology^5–9^ and to monitor enzymatic reactions *in situ*.^10–12^ The growing use of the technology is also reflected in the expansion of the microfluidics industry. One of the most important uses of microfluidics is the controlled mixing of two or more fluid streams, where either one of these streams can contain a special reagent or biological sample meant for a chemical or biological process occurring within the flow.^13^ However, mixing within microscale channels present a bottleneck effect as the system itself processes low Reynolds numbers, allowing only laminar flow to occur. Thus the mixing of different liquids will depend on molecular diffusion rather than turbulent mixing.^14^ Another constraint is allowing enough residence time for the species to interact with each other in the microchannels, thus the flow paths must be longer or designed to allow enough interaction between species.^15^ Hence, microfluidic mixers have been designed to combat these challenges, and are classified as either active or passive mixers according to how the mixing is generated.

Active micromixers involve the introduction of an external energy source into the system for agitating or stirring the sample to enhance the mixing output.^16^ The disturbance is done by producing vortices within the flow path, allowing for the fluids involved to thoroughly mesh and fold on one another, reducing the time necessary for sufficient mixing and not relying primarily on molecular diffusion.^17^ Common active mixing techniques include acoustic/ultrasonic vibrations, pressure perturbation, dielectrophoretic, electrohydrodynamic forces, magnetic or thermal driven processes, providing controlled and changeable components for various applications.^13,14,17^ For example, acoustic micromixers can employ the use of bubbles that are generated within the microchannels and oscillated by the sound waves, creating circulation of the fluid surrounding it.^18^ However, incorporating the external energy sources can increase the complexity of the device itself and the possibility of generating unwanted environmental stresses on more sensitive samples. For instance, electrohydrodynamics, which uses electrical fields to induce mixing, consume a large amount of power and may promote undesirable rise in temperature within the microchambers.^19^ Shear stress and intense vortices created in energized environments must also be taken into consideration when handling biological samples, such as proteins, which can unfold and lose its shape throughout the process.^20^ Denaturing or compromised samples can then generate higher amounts of failure at the output, leading to a loss in biological materials.

Alternatively, passive micromixers generate mixing through the design of the microchannels themselves rather than an external energy source. These systems generally require only pressure or pumping forces used to transport the fluid throughout.^21^ The channel geometry splits or redistributes the fluid streams, inducing chaotic advection and increasing the contact area at the fluid interface.^22^ Since the channel itself can achieve such effects, mixing can be achieved when the flow remains laminar at low Reynolds numbers.^23^ Several ways this type of micromixing has been investigated include T-shaped micromixers, zig-zag channels, and obstacle based designs within the microchannel.^24^ In T-shaped micromixers, two fluids are introduced from perpendicular segments of the channels. Once they both interact, the two species are pushed into a longer channel, where they are mixed downstream by different flow regimes and vortices courtesy of fluid behavior.^25^ Zig-zag channeled micromixers have channels that bend at various angles that give off a zig-zag like appearance, allowing for enhanced mixing performance at lower Reynolds numbers.^26,27^ Obstacle based micromixers have protruding structures that are interwoven throughout the microchannel and are meant to disrupt the fluid flow to prompt the mixing of different species. The obstacles can have various shapes such as cylindrical, triangular, etc.^28,29^ Passive micromixers can employ all three designs together, creating intricate yet effective means of achieving adequate mixing. For instance, Peng et al. developed a T-junctioned micromixer with a zig-zag microchannel filled with bullet-shaped obstacles along the flow path.^30^ They concluded that by the integration of all three elemental designs enabled the synthesis of specialized ZIF-8 nanoparticles, a zinc crystalline nanoparticle, with a deviation of less than 8% between simulation and experimental results. The successful synthesis of ZIF-8 demonstrates that passive micromixers can be highly useful in biochemical applications by optimizing both system design and mixing performance of different species.^31^

The latter of the three previously mentioned passive designs has been adopted for the micromixer presented in this study. Using projection micro stereolithography 3D printing techniques, the fabrication of a passive mixer with baffles placed along the main microchannel is developed to induce secondary flows and chaotic advection that stretch and fold the fluid interface; this device is termed the UltRA Mixer. The mixing efficiency of the micromixer was investigated by numerical simulation compared with experimental results. This study examined the effects of flow rate (and hence Reynolds number), inlet configuration and the number of baffle pairs on mixing quality, together with the simulated helicity field and a scaling estimate of the mixing time. The UltRA Mixer system capabilities were weighed against hand mixing via a pipet, with a displayed application of Penicillin Binding Proteins (PBPs) for the purpose of examining capturing rates of PBPs onto magnetic microbeads supplied in a second fluid stream.

## 2. Results and Discussion

### 2.1. Flow Rate Test between Glycerol and Water combinations

To determine the optimal flow rate for achieving effective mixing of two fluids of very different viscosities within the UltRA Mixer system, flow rate tests were tested at 0.01 mL min^-1^, 0.1 mL min^-1^, and 1 mL min^-1^. With each inlet operated at these rates, the combined flow in the main channel (w_1_ = 450 µm) corresponds to mean velocities of ∼2.1, 21 and 210 mm/s. Using the properties of the pure fluids (water: ⍰ = 1000 kg/m^3^, µ = 1.002 mPa.s; glycerol: ⍰ = 1260 kg/m^3^, µ = 1.412 Pa.s), the Reynolds number (Re = ⍰ Uw_1_/µ) ranges from ∼0.9 to 94 for water and from ∼8 x 10^-4^ to 8 x 10^-2^ for glycerol, confirming laminar flow under all conditions. The corresponding mean residence times in the 5.85 mm baffled section (τ = V/Q, V = 0.93 µL) are ∼2.8, 0.28 and 0.03 s, respectively. Through comparison of mixing performance under each flow speed, the optimal conditions for operation were reported. Glycerol dyed with food-grade Blue #1 dye, and Water dyed with food-grade Red #40 dye, were the components used in the experiment depicted in **Figure 1a**. Given that both fluids are transparent, dyes were used to observe, and analyze the distribution of the two species flowing through the micromixer and subsequent samples. Both fluids were tested in alternate orientations between the two different microchannel inlets to observe effects on the output solution homogeneity for each flow rate. Six trials in total were conducted with a minimum of three outlet samples collected for each. These samples consisted of three wells that were imaged five times each, resulting in n = 15 for each experimental average. The outlet solution was collected in a 96-well microplate. Samples were recorded immediately after exiting the UltRA mixer system to decrease the diffusion between fluids, as both were miscible with each other. Bright field microscopy imaging was used to record the intensity of red, green, and blue (RGB) pixels and the total counts for each associated channel. Each four corners and middle section of the image captured were used to record RGB pixel counts through the use of ImageJ. All bubbles, dust particles, or any such debris found in the image captured were avoided to reduce discrepancies of recorded RGB pixel counts. The amount of RGB pixels varies based on the ratio of the dyed red water and dyed blue glycerol streams in the outlet of the UltRA mixer system, and from there is used to determine mixing quality using variance calculations on the RGB pixel distribution of the image. Absorbance spectra were recorded from 400 to 700 nm in 10 nm steps on a BioTek Cytation 5 reader. The system inlets were labelled as Channel 1 for the side inlet and Channel 2 for the center inlet, as shown in **Figure 1b**. A 3-baffle set UltRA Mixer was used for this experiment as the standard to compare different flow rates and fluid combinations.

**Figure 1.**
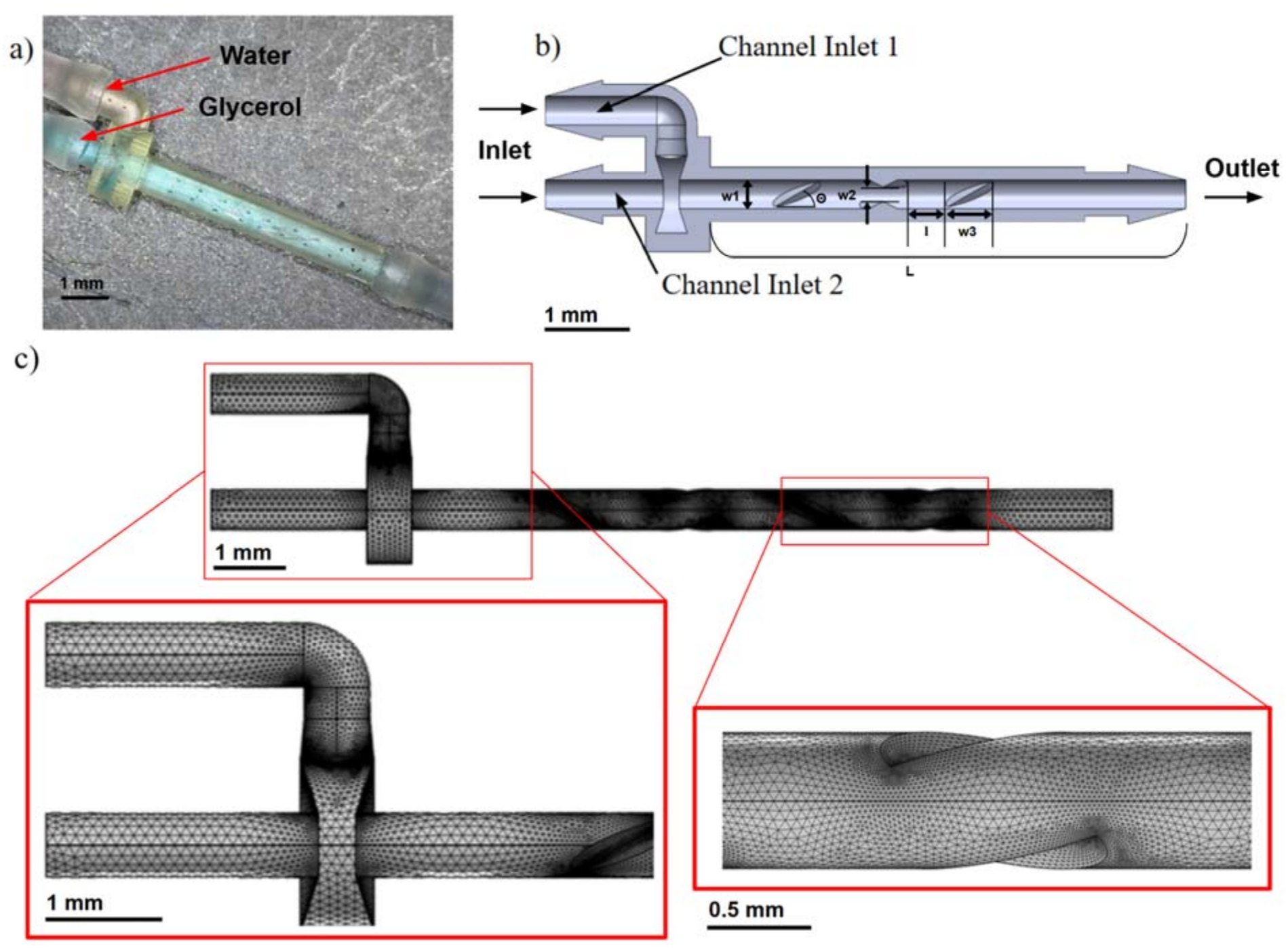
**a)** Visual of Water (red) and Glycerol (blue) entering channel inlets. b) Cross-section of the 3-baffle-pair UltRA mixer showing the two inlets; this device was used as the standard for the flow-rate tests. w1 = 0.45 mm; w2 = 0.225 mm; w3 = 0.779 mm; l = 0.675 mm; θ = 30 degrees; L = 5.85 mm in all experiments except when noted otherwise. **c)** Mesh diagrams comprised for simulations on the mixing platform with insets highlighting the composition at the initial mixing point (bottom left) and surrounding the baffle pairs (bottom right).

Starting with operating conditions of Glycerol in Channel 1 and Water in Channel 2, as shown in **Figure 2a-c**, red, green, and blue counts were more evenly distributed below flow rates of 1.0 mL min^-1^. The larger flow rate 1.0 mL min^-1^ demonstrated greater variance of green and blue counts compared to red, suggesting that there was inconsistent mixing of Glycerol throughout the droplets collected. This was then reflected in the outlet samples collected in the well-plate after bright field imaging. The uneven dispersion of pixel counts for green and blue across intensities indicate larger concentrations of glycerol at certain areas of the microwell and lower ones in other spots. The higher variance between both green and blue counts is also represented in the variance plot shown in **Figure 2d**, where green and blue counts in both 0.01 mL min^-1^ and 0.1 mL min^-1^ were far below that of their 1.0 mL min^-1^ counterparts. We hypothesize that at 1.0 mL min⁻¹ the residence time in the baffled section is ten times shorter than at 0.1 mL min⁻¹ (∼0.03 s vs 0.28 s), leaving insufficient time for diffusion to erase the striations created by the baffles, which is reflected in the broader green and blue distributions in **Figure 2c**. The higher viscosity of glycerol aided in slower movement of the Blue #1 dye to disperse alongside the Red #40, causing regions to not have the same intensities of green and blue counts across the microwell. Interestingly, red counts had the most uniform dispersion across all flow rates, shown via a steady lower variance held despite the increasing flow rates shown in **Figure 2d**.

**Figure 2.**
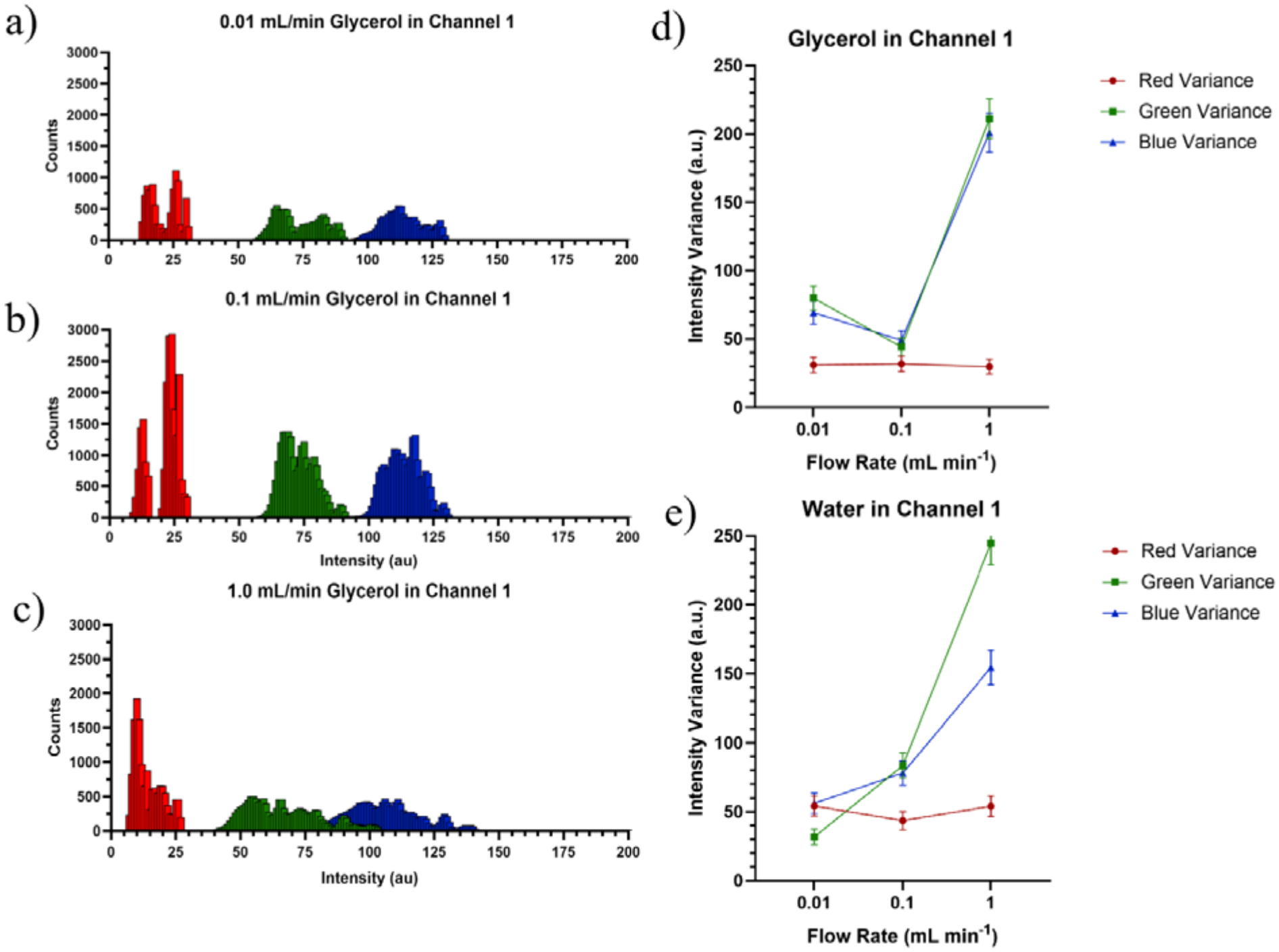
RGB count study of glycerol through channel 1 and Water in channel 2 combinations between various flow rates. **a)** Red, green, and blue pixel Intensity (a.u.) vs Counts, for a flow rate of 0.01 mL min^-1^, **b)** 0.1 mL min^-1^, **c)** and 1.0 mL min^-1^. **d)** Calculated variances of red, green, and blue counts across different flow rates for glycerol in channel 1/Top channel. **e)** Calculated variances of red, green, and blue counts across different flow rates with Water in channel 1/top channel. All data points in (**d**) and (**e**) represent the average of three trials, imaged 5 times each (n = 15) with error bars representing one standard deviation.

Moving forward with Water in Channel 1 and Glycerol in Channel 2, similar results are seen with larger variation in green and blue counts shown with a flow rate of 1.0 mL min^-1^, shown in **Figure 2e**. Due to such little difference between the two combinations, it was concluded that the largest flow rate, 1.0 mL min^-1^, produced inadequate mixing of both fluids.

We also see that, again, red counts had little variation throughout all the flowrates, evidenced by **Figure 2e**. To investigate further into this trend, controls of water dyed with food-grade Red #40 dye, glycerol dyed with food-grade Blue #1 dye, and hand mixing via a pipet of both mixtures were captured by Bright field imagery, with their variances of red, green, and blue pixels also calculated. It is revealed in **Figure 3a**, that throughout the controls, red counts were captured to have the lowest variance throughout each microwell, with it being slightly higher in the water control sample. The results point to the likelihood that since water exhibits a low viscosity, the Red #40 dye is able to disperse more evenly across the well plate, thus creating low variance of the red counts across the captured bright field image. Therefore, looking at the handmixing control (**Figure 3b**), which served as the benchmark for complete mixing of these two solutions, green and blue count variance were identified as major indicators of ideal mixing. This result pointed to glycerol being the most significant factor in even dispersion of the fluid throughout the microwell and droplet samples collected.

**Figure 3.**
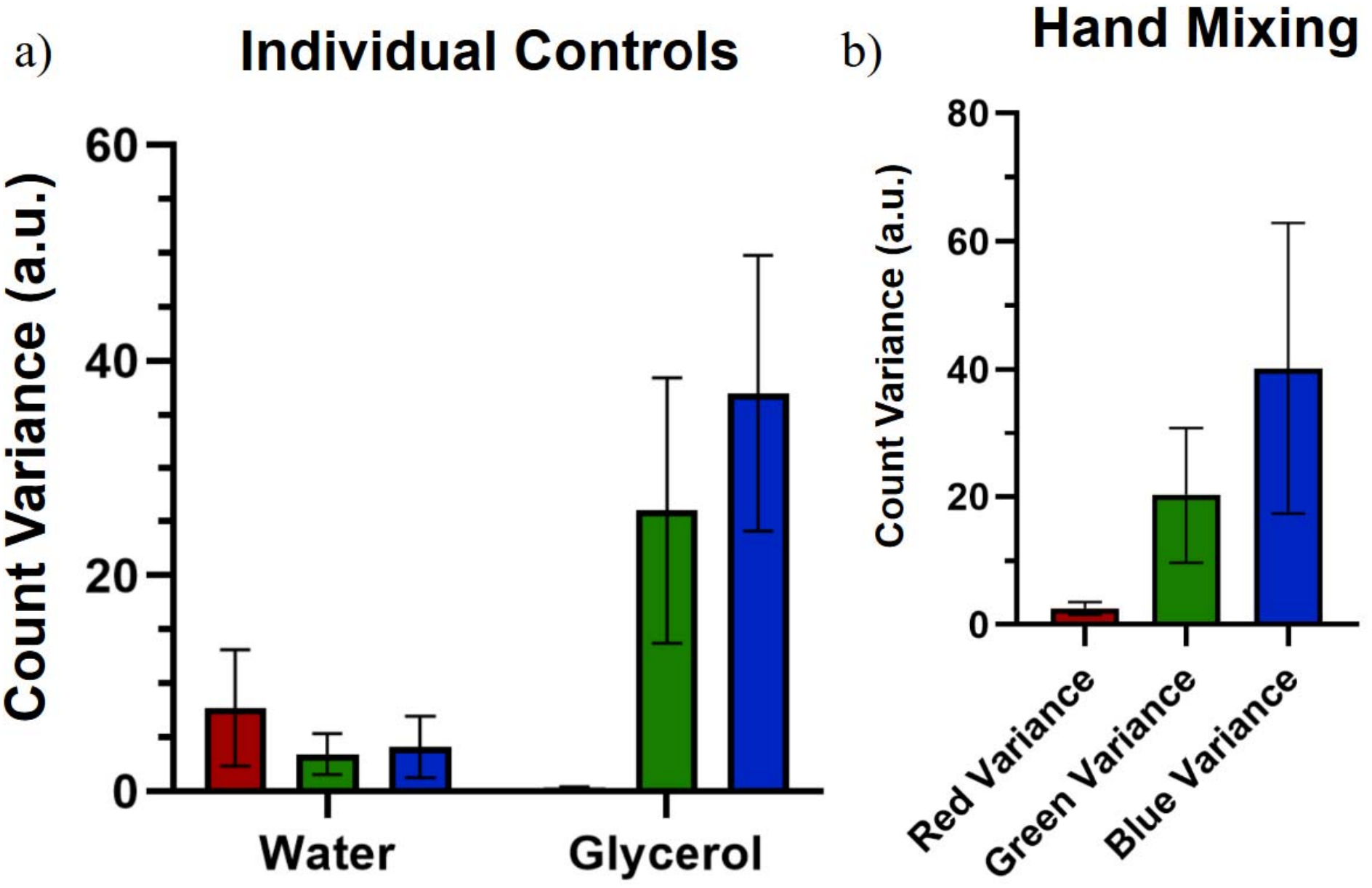
**a)** Controls of Handmixing, Red control (water dyed with food-grade Red #40 dye), and Blue control (glycerol dyed with Blue #1 dye) red, green, and blue variances from Bright field imagery taken. **b)** Measuring of the red, green, and blue variance resulting from hand mixing as a control against the microfluidic mixer. All data points represent the average of three trials, imaged 5 times each (n = 15) with error bars representing one standard deviation.

Coming from the previous conclusion that the largest flow produced nonideal mixing outputs, a comparison between flow rates of 0.1 mL min^-1^ and 0.01 mL min^-1^ shows notable similarities of low variance between both fluid combinations. This indicates that sufficient residence time in the baffled section was needed for diffusion to complete the mixing initiated by chaotic advection, which was not achieved at the highest flow rate. With glycerol in Channel 1, 0.1 mL min⁻¹ gave the lowest green and blue variances (**Figure 2d**), whereas with water in Channel 1 the variances at 0.1 mL min⁻¹ were modestly higher than at 0.01 mL min⁻¹ (**Figure 2e**). Because 0.1 mL min⁻¹ provides a ten-fold higher throughput while keeping mixing quality comparable to the slowest rate, and approaching that of the hand-mixed control (**Figure 3b**), it was selected as the standard operating flow rate for further testing.

### 2.2. Baffle Set Test

This study was conducted to determine the effect of varying the baffle pair number in the mixing output quality compared with designs containing fewer or no baffle sets throughout the main microchannel length of the UltRA mixer system. Each baffle pair corresponds to one of the alternative structures shown in Figure 4, either in inclined elliptical baffle or a pair of opposing wall protrusions. A baffle set number of 0 was used as the control, and the number of baffle sets was steadily increased from 1 to 3, 4, and 5 sets as displayed in **Figure 4**. A flow rate of 0.1 mL min^-1^ was used for each baffle set test, as determined from the previous experiment, to ensure a higher likelihood of producing uniformly mixed outputs. Water dyed with food-grade Red #40 dye was pushed through the side inlet, Channel 1, while glycerol dyed with food grade Blue #1 dye was flowed through the central inlet, Channel 2, for the experimental setup. Similar to the previous examination, a minimum of three samples were collected in series within the wells of a 96-well microplate. The samples were then immediately analyzed using Bright-field color microscopy to obtain RGB images of each microwell sample, which were further examined with the aid of ImageJ to capture the number of red, green, and blue pixels present within 5 regions around each image. Variance calculations for RGB pixel counts were then performed to better understand the distribution and spread of the dyed glycerol and water throughout the collected outlet solutions and microwell samples.

**Figure 4.**
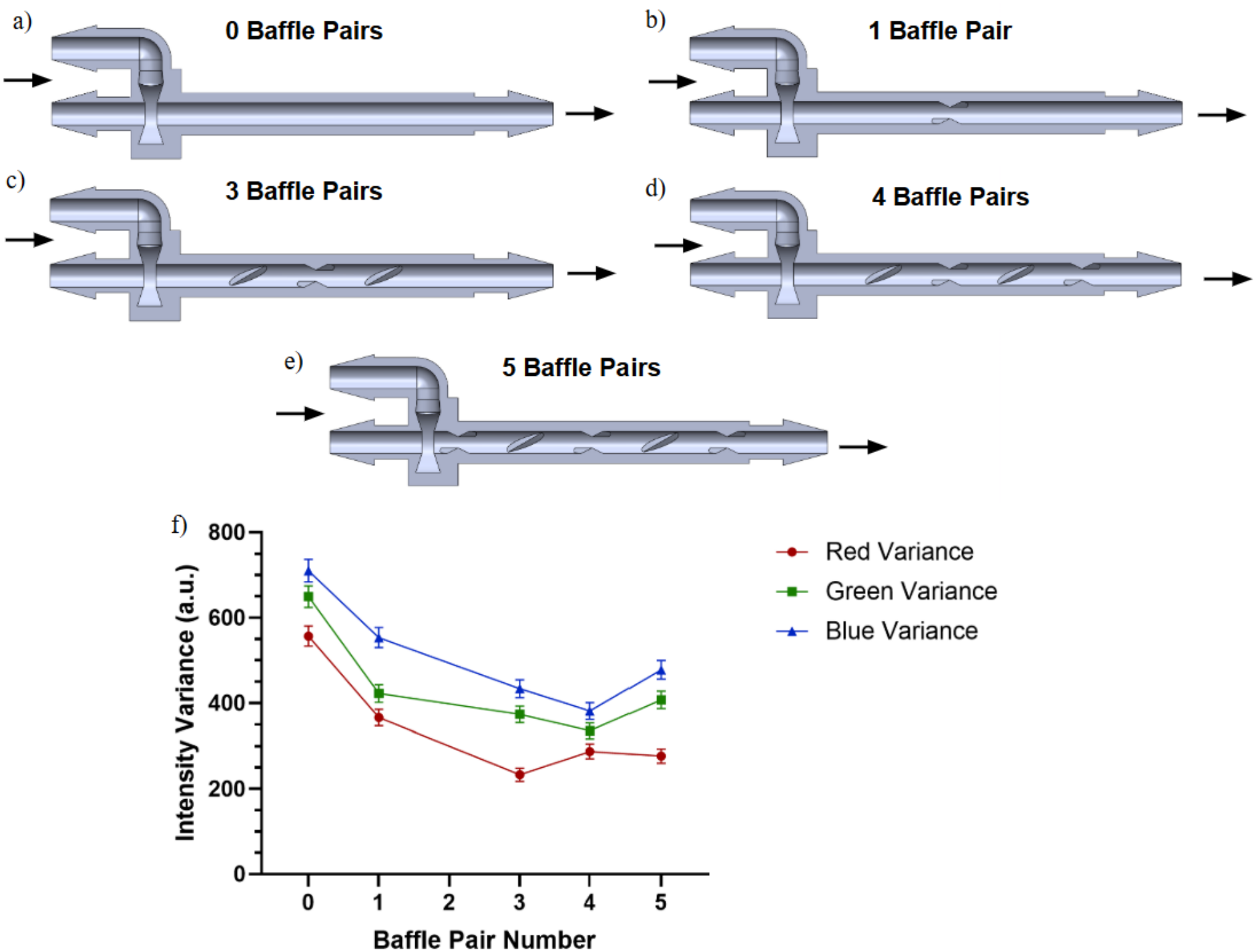
3D-CAD models showcasing the cross sections of UltRA mixers with varying baffle set quantities, from **a)** 0-baffle sets, **b)** 1-baffle set, **c)** 3-baffle sets, **d)** 4-baffle sets, **e)** 5-baffle sets. **f)** Graphical representation of the effect baffle pair numbers along the central channel have on reducing the variance observed in the outlet mixing solution. All data points represent the average of three trials, imaged 5 times each (n = 15) with error bars representing one standard deviation.

From the results for 0-baffle and 1-baffle set tests, with the geometries shown in **Figure 4a,b** there was an observed large dispersion in the intensity of the red, green, and blue pixels across the recorded range for both variations. Thereby, it was inferred that there were regions of high concentrations of both glycerol and water throughout the microwell, indicating high levels of inhomogeneity. As the pixel counts across all five regions analyzed from each microwell image have an uneven amount of color pixels captured, the increased variation and subsequent decrease in quality of mixing was apparent. Uniform distribution of both fluids would have very little deviation in the number of colored pixels at a given intensity collected from different areas of the microwell, yet for 0- or 1-baffle pair, the opposite effect was reported across the intensity range as there is an uneven and broad disbursement of all three colors measured. These results suggest that without the aid of baffles to guide the folding of the fluids to increase the interfacial area and the accompanying diffusion kinetics, poor circulation between fluids occurs. Without baffles, no secondary flow is generated to stretch and fold the interface, so mixing relies on diffusion across the full stream width. This subsequently reduces performance of the devices as no helicity is present along the channel. Through minimal fluid mixing, a non-homogenous mixture was produced. This result was supported by the elevated variance levels showcased in the bright field image analysis that was performed. The 0-baffle set exhibited the highest variance amongst all other baffle set designs, followed by the 1-baffle-pair device, validating our previous assumption that no baffles present would produce inadequate mixing outputs compared to ones that at least have two baffles present along the flow path.

In contrast, when examining the designs containing 3-baffle sets and higher (**Figure 4c,d**), less scattering of RGB pixel counts was observed among the 3-,4-, and 5-baffle set designs by comparison. More compact and intense pixel counts led to less variation in the measurements, resulting in greater uniformity as the number of baffle sets increased beyond the two low-baffle conditions previously discussed. Additionally, the tighter variance observed in the higher order baffle mixers was compared against the 0-baffle control and 1-baffle system, demonstrating an apparent drop in variance amongst all colored pixel counts as the number of baffle sets increased, highlighted in **Figure 4f**. This was consistent with the assumption that the protruding internal structures of the baffles induced clockwise and counterclockwise helicity of the fluid particles, consistent with the alternating sign of the simulated helicity discussed later, promoting chaotic advection to occur as the fluid streams are stretched and folded along the channel length. Through increased length of the fluid streamlines under the proposed laminar conditions, the interfacial area between components allows for greater diffusion and mixing. Given the low Reynolds numbers involved, this enhancement is attributed to geometry-induced secondary flows rather than to inertial vortices or turbulence commonly employed for microfluidic mixing.

Contrary to expectations, the 5-baffle set design, shown in **Figure 4e**, exhibited a greater amount of variance between its green and blue pixel counts compared to the 3- and 4-baffle set designs. Rather than achieving a tighter cohesion between the two color counts as seen in UltRA mixer models with lesser baffle pair numbers, the 5-baffle set iteration induced lower homogeneity in the outlet stream. Elevated variance across each of the two color counts was also observed for the 5-baffle set, while 3- and 4-baffle set designs show relatively improved mixing quality. One possible explanation, which remains to be confirmed, is the irregular flow observed in the 5-pair device (**Figure S1**). We hypothesize that, with the baffles more closely spaced, the viscous glycerol stream is channeled through the gaps between neighboring baffles rather than being rotated by each of them, which would reduce the effective folding per baffle. This would reduce the net helicity in the microfluidic platform, leading to uneven dispersion of the fluid in the outlet and greater variance in reported mixing quality.

The findings presented in this study indicated that increasing the number of baffle structures along the length of the UltRA Mixer system promoted greater intermixing of high and low viscosity fluids, demonstrating the potential of the passive micromixing system. Additionally, the density of baffle pair sets exhibited an ideal zone since the largest baffle set configuration exhibited slightly higher variance in collected outputs. This effect could be improved in later studies through investigations of baffle spacing and separation from the initial junction where the inlet streams met. The results from this investigation suggested that the 3- and 4-baffle set designs provided the most consistent mixing performance and therefore were the most suitable number of baffle sets for the current channel design. This study was limited to 5-baffle sets as the channel length was kept consistent across all tests conducted, therefore further research should investigate whether a longer main channel that can accommodate additional baffle sets would produce lower variance color pixel counts in collected samples. Based on the results of this study, the 4-baffle set was selected as the new standard design to be used in the subsequent application tests. Four pairs were preferred over devices containing three sets of baffles as they demonstrated the lowest green and blue variances, which Section 2.1 identified as the most sensitive indicators of glycerol dispersion.

### 2.3. Numerical Results

A three-dimensional finite-element model was developed to reproduce the UltRA mixer experiments. The computational domain consists of two inlets that merge into a main channel with staggered baffles, and configurations with four and six baffle pairs were examined. To resolve the periodic flow structure over several baffle cycles, the simulations used an extended 14 mm channel; the flow around each baffle pair is representative of the 5.85 mm devices tested experimentally. Deionized water and glycerol are introduced through the upper and lower branches, respectively, each at 0.1 mL min^-1^. Because the two liquids are fully miscible, the Laminar Flow interface was coupled to Transport of Concentrated Species in COMSOL Multiphysics 6.4, so that the continuity and Navier–Stokes equations are solved together with a convection–diffusion equation for the glycerol mass fraction. The model parameters specified water and glycerol densities of 1000 and 1260 kg m^-^³ respectively with dynamic viscosities of 1 mPa.s and 1.41 Pa.s utilized for water and glycerol respectively. A water–glycerol binary diffusion coefficient of 1.025 × 10 □□ m² s⁻¹ was prescribed. This value corresponds to dilute glycerol in water; because the diffusivity decreases substantially at high glycerol fractions, the simulations likely overestimate the diffusive mixing in glycerol-rich regions, and the computed mixing times should be regarded as lower-bound estimates. A stationary flow solution was computed first, followed by a transient species-transport study extending to 5 s. Normalized glycerol concentration profiles were extracted along the device axis and at downstream cross-sections, recording the expected mass fraction of the components at the given cross-section (**Figure 5**). The axial gradients were then substituted into the mixing-time equations for later analysis.

**Figure 5.**
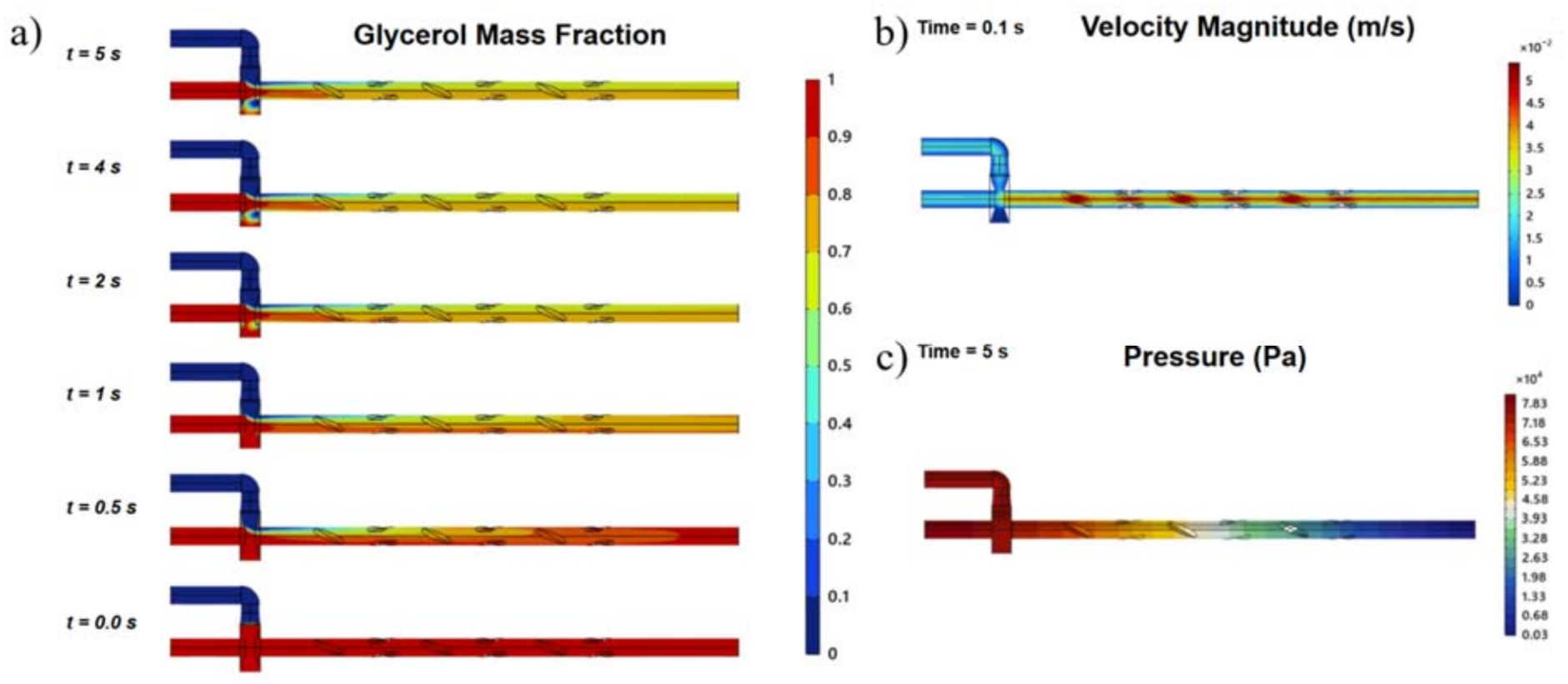
**a)** 3D model reflecting the changing glycerol concentration over a 5 second timescale within the UltRA mixer channel with 6 baffle pairs. Local glycerol mass fractions are represented on the right. Here, the glycerol was added through the bottom channel with water in the top tubing. **b)** Simulation highlighting the magnitude of particle velocity as they pass through the baffle pairings. Velocity was recorded in m s^-1^ and represented on the right by color intensity. **c)** Representation of pressure drop across the 3D model as fluid components accelerate along the baffle channel, measured in Pa.

The total-flux streamlines were colored according to the water concentration in the four-baffle UltRA mixer at a flow rate of 100 µL min^-1^ and t = 2 s (**Figure 6a**). In the model, water and glycerol enter through separate inlets, creating regions with different compositions. High water concentrations are observed in the upper inlet branch. Near the inlet junction, the plotted paths bend sharply, and several broad, loop-like structures are visible. As the liquids move through the mixer, the channel geometry redirects their transport paths and can bring regions with different compositions into closer contact within the baffled section. As the liquids are redistributed through the mixer by convection, molecular diffusion acts to reduce concentration gradients between regions of different composition. The observed concentration pattern is consistent with these transport processes, with water concentration decreasing along the plotted paths toward the downstream region, where intermediate concentrations become visible. In laminar flow, this redistribution can facilitate diffusion, but it does not necessarily produce a uniform mixture within the available residence time. Therefore, although water and glycerol are fully miscible, local concentration differences were important to investigate.

Helicity describes how local fluid rotation is oriented relative to the direction of fluid motion. The local helicity density is defined as h = u · (∇ × u), where u is the velocity vector and ω = ∇ × u is the vorticity vector, which is the curl of the velocity field and describes the local rotation of fluid elements. In the UltRA mixer, helicity helps characterize the rotational flow structures associated with the staggered baffles. The spatial distribution of helicity therefore provides insight into how the baffle arrangement modifies the flow and may support mixing. **Figure 6b** shows the directional contributions to local helicity density along the sampled line in the six-baffle UltRA mixer at t = 5 s. The x-direction contribution dominates the profile, with three pronounced positive peaks alternating with three negative peaks. The local helicity density is expressed as (*h = u_x_w_x_ + u_y_w_y_ + u_z_w_z_*). The dominance of the x-direction contribution is consistent with axial flow coupled with streamwise vorticity. Although the y- and z-direction contributions are smaller, transverse fluid motion may still occur within the central mixing chamber and baffle pairings. The arrangement of passive mixing structures influences the pattern of secondary rotational flows.^32,33^ In the present UltRA mixer, the six major extrema in the streamwise helicity contribution correspond to the six baffle locations, with the sign alternating between successive baffles. Since (*h_x_ = u_x_w_x_*), this alternating sign indicates reversals in streamwise vorticity, provided that the axial velocity remains positive at the sampled locations. The staggered arrangement of the baffles promotes stretching and folding of the interface between the two fluid streams. These deformations can increase the contact area and reduce the distance over which molecular diffusion must act, thereby facilitating mixing.

**Figure 6.**
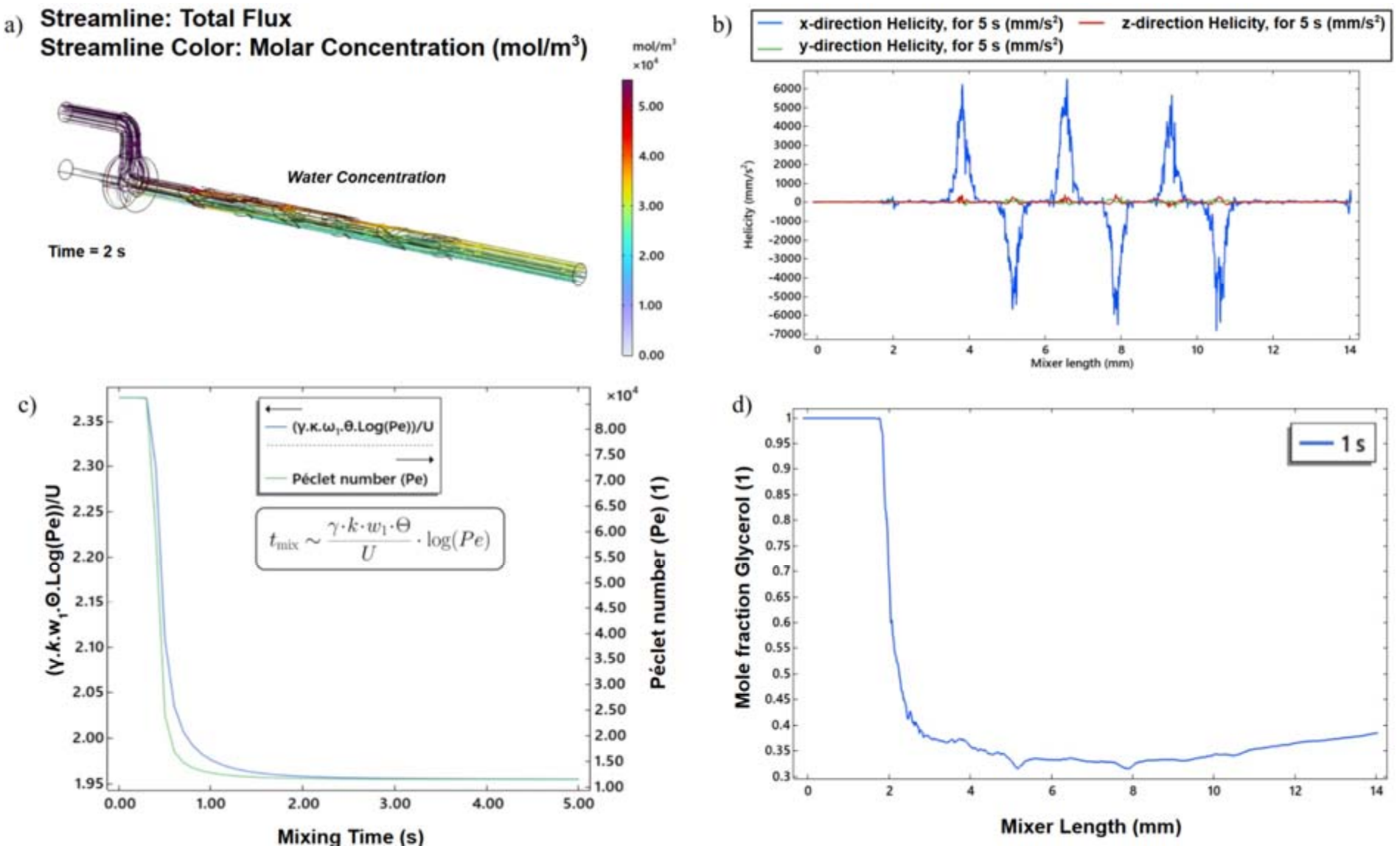
**a)** Simulated total-flux streamlines colored by water molar concentration (mol m^-^³) in the four-baffle UltRA mixer at a flow rate of 100 µL min^-1^ for t = 2 s. The color illustrates the redistribution of water with spatial concentration differences persisting within the baffled channel. **b)** Directional contribution to local helicity along the sampled line in the six-baffle UltRA mixer (t = 5 s). The streamwise contribution dominates the profile, exhibiting three alternating positive and negative peaks associated with successive baffle locations. The transverse contributions remain comparatively small. **c)** Temporal evolution of the evaluated mixing-time scaling expression (left axis) and the Péclet number (right axis) during the 5 s transient COMSOL simulation. Following a brief initial period of limited variation, both quantities increase and gradually approach nearly constant values. **d)** Simulated glycerol mole fraction in the UltRA mixer at t = 1 s along the central axis. This profile reflects a transient state, before the initially glycerol-filled channel is fully flushed; at steady rate a 1:1 volumetric mixture corresponds to a glycerol mole fraction of ∼0.2. The profile shows a glycerol-rich upstream region followed by a sharp decrease in mole fraction with smaller downstream variations.

Mixing time is defined as the time required for initially separated liquids to reach a specified degree of compositional uniformity. To interpret mixing in the UltRA mixer, a scaling model is considered that relates this characteristic time to the mixer geometry, flow velocity, and molecular diffusion. The model assumes that successive interactions with the baffles stretch and fold the fluid layers, progressively reducing their characteristic thickness. This thinning shortens the diffusion distance, allowing molecular diffusion to reduce concentration gradients more rapidly. The mixing-time scaling expression was evaluated using the flow velocity obtained from the COMSOL simulations. The Péclet number was calculated as (Pe=UL/D), where (U) is the characteristic flow velocity, (L) is the characteristic length, and (D) is the molecular diffusion coefficient. For the selected geometry and fluid pair, (L) and (D) were held constant. With L = w_1_ = 450 µm, U ≈ 21 mm/s, D = 1.025 x 10^-9^ m^2^/s, Pe ≈ 9 x 10^4^. The resulting (Pe), together with the corresponding velocity and geometric parameters, was then used to evaluate the full expression of the mixing-time scaling relation. A scaling model is used to relate the characteristic mixing time in the UltRA mixer to its geometry and flow conditions. Mixing time is estimated by matching the time required for convective transport over these cycles with the time required for molecular diffusion across the thinner layers. The temporal evolution of the evaluated mixing-time scaling expression (left axis) and the Péclet number (right axis) during the transient simulation was showcased in **Figure 6c**, with the inset describing the derived governing equation. Following a brief initial period of limited variation, both quantities increase and gradually approach nearly constant values. The scaling expression exhibits a much smaller relative change than the Péclet number over the simulated interval. Its approach to a plateau indicates that the calculated characteristic mixing timescale becomes nearly time independent during the later stage of the simulation. Evaluating the scaling relation with γ = w_2_/w_1_ = 0.5, k = (1+w_3_)/w_1_ ≈ 3.2, U ≈ 21 mm/s, and Pe ≈ 9 x 10^3^ gives t_mix_ ≈ 0.17 s, shorter than ∼0.28 s mean residence time in the baffled section, indicating that the stretching and folding mechanism can complete mixing within the device. Further, **Figure 6d** shows the mole fraction of glycerol along the UltRA mixer at different axial positions after mixing for t = 1 s. The profile exhibits a glycerol-rich upstream region followed by a sharp decrease in mole fraction. Under the modeled laminar flow conditions, convection transports and redistributes water and glycerol within the channel, while molecular diffusion acts to reduce local concentration gradients. Farther downstream, the smaller variations in mole fraction indicate a more gradual change in composition along the sampled path. Since the UltRA mixer is intended for shear-sensitive proteins, the shear force rates in the device were estimated from the flow conditions. For laminar flow in the 450 µm channel at the operating condition (0.2 mL/min combined), the mean wall shear rate is (4Q/(πR^3^)) ≈ 3.7 x 10^3^ s^-1^. Locally, the flow accelerates to a peak velocity of ∼5.5 cm/s between the baffles (Figure 5b), across the 225 µm gap this corresponds to local shear rates of orders 10^3^ s^-1^. By comparison, aspirating 100 µL through a standard 200 µL pipette tip (orifice diameter ∼0.5 mm) in 0.5-1 s produces wall shear rates of ∼10^4^ s^-1^, applied repeatedly during manual mixing. The UlRA mixer therefore exposes the protein to shear rates roughly an order of magnitude lower than pipetting, for only ∼0.3s, and within a closed channel free of air-liquid interfaces that are a major driver of protein aggregation.^21^ These values are also well below the shear rates (∼10^5^ s^-1^) that alone did not cause aggregation of a concentrated antibody formulation.^34^ Finally, the simulated pressure drop (∼78 kPa, Figure 5c) is of the same order as a Hagen-Poiseuille estimate for glycerol over the simulated channel (∼65 kPa), supporting the consistency of the flow solution.

### 2.4. Integration of UltRA Mixer System with Protein Binding Application

To demonstrate the utility of the UltRA mixer in a biochemical workflow, a testing assay was devised to highlight the effective and controlled mixing of Penicillin Binding Proteins (PBPs) in complex solutions. Conventional mixing strategies of biological materials using hand pipettes, vortexing, or sonication techniques can lead to disruptions in the protein structure through unfolding, degradation, or cross-linking with adjacent components. For this assay, the PBP proteins were desired to be functionalized across the surface of micron-size magnetic beads (MBs) via metal-chelate coordination for later use as a capture mechanism of small drug molecules. Proper suspension of the protein structure is critical in this system as a means to prevent aggregation of the biological structures and microparticles in solution. This was controlled via altering the concentration of surfactant compounds and solution viscosity. Desirable final mixture conditions were determined to be in 50% glycerol with 0.01% Tween-20 surfactant to limit aggregation once the MBs were functionalized with the protein.

For this application, the UltRA mixer containing the 4 baffle pairings was employed in two separate instances. First of which saw the combination of the aqueous protein component with the binding buffer solution described. The protein was added at a concentration of 100 µg/mL in channel 1, being added to a 50% glycerol/DI water by volume solution in channel 2. This was done with 50 µL of protein introduced through the upper channel, while 150 µL of the 50% glycerol was added via the bottom channel to increase the total volume of the solution in later assay steps and optimize buffer properties. To achieve this, the two fluids were flowed at controlled speeds using surgical tubing which was passed through micro peristaltic pumps (CHANCS Mini 8mm Precision Gear Stepper Motor). Flow speed and duration were also directly altered via a series of Arduino GIGA display boards integrated with a custom Visual Studio code (**Figure S2**) at speeds optimized in previous flow experiments. This allowed for the two fluids with varying volumes to be appropriately mixed such that they finished passing through the UltRA mixer at the same time. Since this step implemented a 1:3 volumetric ratio with peristaltic pumps rather than syringe pumping, its flow conditions differ from the 1:1 characterization in Section 2.1-2.1. The residence time of the fluids in the baffled channel was below one second.

The second instance of the UltRA mixer microfluidic application was used for direct mixing of the PBP structures in 50% glycerol with MBs that had been previously suspended in a binding buffer. After adjusting the composition and volume of the PPB solution in the previous step, functionalization of the MBs was done with both fluid components exposed to the same pumping conditions through both channels of the UltRA mixer inlets. Following passage through the UltRA platform at 0.1 mL min^-1^, the PBP-MB conjugate was incubated with hydrogen peroxide at 4^°C^ for 5 minutes to lock in the chelation bond, making the protein binding irreversible and limit later unlinking of the protein from the bead. Negligible clogging or bead accumulation was observed in the channel during these runs.

To evaluate the effect of the UltRA mixer on improving quality in this application, a fluorescently labelled antibiotic drug molecule was introduced to the final PBP-MB complex and incubated for 90 minutes at 37^°C^ to accelerate protein binding kinetics. From this coupling reaction, the supernatant solution was collected after isolating the PBP-MBs on a magnet against the vial sidewall. The fluorescent intensity of the supernatant was recorded and compared to a stock solution of the antibiotic added as a means to report the capture rate of the drug molecule in the protein binding domains, subsequently determining the impact of the UltRA mixer device applied to the protein assay. Compared to hand mixing techniques which reported a capture rate of the fluorescent antibiotic of approximately 48%, the 5.85 mm UltRA mixer improved the capture rate to roughly 70%, an increase of ∼22 percentage points (∼50% relative to hand mixing). We attribute this improvement to the reproducible, controlled contacting of the protein and bead streams. Possible contributions include more uniform dispersion of the beads and protein macromolecules, which improves access to binding sites while reducing the exposure of the protein to the local stresses of repeated pipetting. Protein conformation was not measured directly here, so the relative importance of these mechanisms remains to be established. Together with the low shear rates, sub-second exposure and absence of air-liquid interfaces estimated in Section 2.3, these results support the use of the UltRA mixer for handling shear-sensitive proteins.

## 3. Conclusion

This study presents a novel passive microscale mixer dubbed the UltRA Mixer system. This device was designed with structured baffle pairs along the flow path to perturb the otherwise stratified laminar flow typical of microfluidic systems. Unlike planar mixers produced by soft lithography, high-resolution additive manufacturing allows inclined, out-of-plane baffles to be built directly into a circular channel in a single step, and has already enabled tailor-made fluidic devices for demanding sample-delivery applications.^5,35^ In addition, most passive micromixers are characterized with fluids of similar viscosity, whereas many biochemical workflows, such as diluting proteins into glycerol-containing storage or binding buffers, require mixing of streams with very different viscosities. Here, the UltRA mixer was evaluated with water and pure glycerol, a viscosity contrast of roughly three orders of magnitude, and its characteristics were compared with representative passive micromixers in **Supplementary Table S1**.^26,28,29,32,36^ By having these obstacle-based structures along the main microchannel, helicity of the components was induced and chaotic advection occurred, allowing for increased micromixing outputs over solutions with relatively low Reynolds numbers. By inducing movement between the two streams, an increased interfacial area and the subsequent diffusion rate was increased. These effects were characterized experimentally and interpreted with the aid of finite-element matrix simulations.

Numerical simulations were conducted within COMSOL Multiphysics to further investigate the quality of mixing along the central channel at identical timescales to experimental results. The simulations resolved the evolution of the composition field and the alternating streamwise helicity generated by successive baffles. The scaling analysis indicated a characteristic mixing time (∼0.17 s) shorter than the residence time in the baffled section (∼0.28 s). A scaling relation for mixing by chaotic advection, adapted from Song et al. was formulated to explain fluid mixing time within the microfluidic device, accounting for the various parameters of the baffle pairs, overall channel dimensions, and the composition of the fluids as they were exposed to chaotic advection under helical conditions while remaining in the laminar regime.^37^ These trends were consistent with the experimental observations recorded and through integration within a protein binding assay.

Experiments conducted for the mixing of glycerol and water at different flow rates showcased the ability of the UltRA mixing system to approach the homogeneity of hand mixing under controlled flow conditions. This factor was especially critical in protein mixing applications where the irregular and uncontrolled forces exerted on fragile components within the fluids by hand pipetting could degrade the macromolecules and lessen the performance of the assay. The estimated shear rates in the UltRA mixer (∼4 x 10^2^ s^-1^ at the walls and of order 10^3^ s^-1^ near the baffles) are roughly an order of magnitude below those of pipette aspiration, and exposure lasts only ∼0.3 s in a closed channel without air-liquid interfaces. A flow rate of 0.1 mL min⁻¹ offered the best balance between throughput and mixing quality. Additionally, baffle set numbers between 0 pairs and 5 pairs were tested, with higher numbers of baffle sets along the internal channel producing minimal variance in RGB pixel counts across outlet samples collected. This effect was especially apparent when compared to 0 and 1 baffle pair present, where 4 baffle pairs reduced the variance in all color channels by ∼46–49% relative to the unbaffled channel, indicating the important presence these baffle set structures have on the final output of mixing between high and low viscous liquids. Conversely a higher variance was observed for 5 baffle sets within the UltRA mixer, possibly due to the internal features being too closely spaced, allowing the streamlines to bypass the passive mixing obstacles.

The subsequent evaluation of the usefulness of the UltRA mixing microfluidic platform was verified through exploring PBP capture rates on additional microparticles in a secondary fluid. Testing this system with fragile and complex solutions also provided a basis for potential future applications of the UltRA Mixer system further into bioconjugation and chemical formulating industries. As observed by the improved capture rate of the PBP-MB complex following combination in the mixer against hand pipetting, the value of the platform was observed. Together these results suggest that the UltRA Mixer system can undergo facile integration with readily available microtubing, syringes, and various solution compositions to be applicable in an array of research areas.

The work presented here on the UltRA mixer system demonstrated improved microfluidic mixing with high homogeneity and low external requirements. The formation of protein-functionalized microbeads through the passive geometric manipulation of laminar fluid streams further expanded the applicability of the platform for unique and novel studies. Future explorations suggested may include investigating other biological and chemical processes that can implement different combinations of solvent viscosities, particle interactions, and environmental parameters that could influence the effectiveness of the UltRA mixer output. Additionally, future work will aim to optimize the geometry along the flow path, such as designing a longer microchannel to insert extra baffle sets, investigating necessary baffle spacings, and the required separation from the initial junction where the inlet streams meet to the first baffle plates. The findings of the research conducted have potential outcomes to help aid in the integration of a reliable and non-complicated micromixer for biological, biochemical, pharmaceutical, and other industry fields to produce adequate mixing solutions at small laminar flow conditions. Future studies could further refine the characterization of the UltRA mixer by incorporating in-channel imaging to resolve mixing directly within the device, concentration-dependent transport properties to better capture the behavior of glycerol-rich regions, and structural assays to directly assess protein conformation following mixing.

## 4. Experimental Section/Methods

### 4.1 UltRA Mixer Fabrication

The micro-scale structure manufacturing of the UltRA Mixer was fabricated via additive manufacturing using a commercial microArch P140 ultra-high-resolution 3D printer from Boston Micro Fabrication (BMF). The formation of the device was achieved by implementing a micro-projection stereolithographic process to realize micron-level geometrically accurate structures. The printing process of the UltRA Mixer was constructed by 20 µm layers that build upon each other using High-Temperature Liquid (HTL) photopolymer resin purchased from BMF as well.

### 4.2 Syringe Pump Setup for Flow Rate and Baffle Number Tests

A syringe pump (New Era Pump Systems Inc.; Model 300) was used to dispense both water and glycerol through the UltRA mixer. Pump speeds were adjusted between 0.01mL min^-1^, 0.1mL min^-1^, and 1mL min^-1^ for the flow rate test. Each inlet was driven at the stated flow rate. Settings for the pump were implemented according to the experiment of interest where the syringe inner diameter entered into the pump was 20 mm and the volume to be dispensed at 5 mL. These were kept constant throughout both the flow rate and baffle test studies. Plastic tubes of around 13 cm were used to attach the syringes containing both Glycerol and Water to the UltRA mixer, as well as one for the outlet of the mixer. Glycerol was dyed with food-grade Blue #1 dye with a ratio of 10 mL/100 mL of dye to glycerol. Similarly, water was dyed with food-grade Red #40 dye with a ratio of 10 mL/100 mL of dye to water. Sample droplets were collected into 96-well plates from the outlet of the UltRA Mixer for each trial. Well-plate samples were placed into a BioTek Cytation 5 plate reader where pictures of each well were captured with Bright field imagery for further color analysis by ImageJ.

### 4.3 Color Signature Analysis across Well-Plate Images

For analysis of mixing outputs from each experiment, pictures taken from a BioTek Cytation 5 plate reader of the color of droplets in the well plate were used to analyze red, green, and blue pixel counts captured throughout the image. ImageJ was used to count how many red, green, and blue pixels were from the four corners and the middle of the image taken for analyzing uniformity of RGB counts throughout the well plate (**Figure S3**). The average counts between replicates were done and formed into histograms to showcase uniformity and tightness throughout RGB pixel counts. Bubbles encountered in images were avoided from ImageJ analysis to decrease discrepancies of RGB counts captured.

### 4.4 Statistical Analysis

Data are reported as mean ± standard deviation of n = 15 independent runs, each comprising 3 wells and five image regions per well. Differences between flow rates and between numbers of baffle pairs were assessed by one-way ANOVA with Tukey’s post hoc test, and capture efficiencies obtained with the UltRA mixer and with hand mixing were compared by a two-tailed Student’s t-test; p < 0.05 was considered significant. Analyses were performed in GraphPad Prism Version 11.

### 4.5 Simulations

To elucidate the chaotic mixing pattern, a mixing scaling law with various parameters of the mixer was derived for the UltRA mixer. The mixing time of the UltRA mixer was deduced as tmix ∼ γ. k. w_1_. θ / U . ln (Pe). Here Pe is the Peclet number, □ is characteristic dimension ratio, k is velocity relaxation-distance equilibrium constant, w_1_ is the diameter of the mixer and θ is the total angle of fluid particle rotation between 2 baffle pairs.

In general, for T-mixer and hydrodynamical flow focusing mixers the mixing time (t_mix_) is defined by the surface area of the fluid contact and the effective diffusion time.

For the UltRA mixer, there are several factors which are more dominant than the effective diffusion time due its unique pattern of chaotic flow. Based on the computation fluid dynamics simulations, for each fluid cycle, three major factors have been considered significant to represent the chaotic flow in UltRA mixer in addition to the effective diffusion time and the velocity. First, is the angle of fluid rotation (θ), then the distance between the baffles in each pair (w_2_), and finally axial distance traversed by a fluid particle per cycle (w_4_). The axial distance traversed by the fluid particle can be written as the sum of the axial distance between each baffle pair (w_3_) and twice the velocity relaxation distance (*l*/2). Since the fluid particle experiences chaotic flow in the UltRA mixer, the velocity relaxation distance (*l*/2) can be approximated to the axial distance traversed by a fluid particle per cycle (w_4_). A baffle inclination of 45° was selected on the basis of preliminary CFD simulations to minimize backflow behind the baffles.

In the UltRA mixer, for 1 cycle (n = 1) of chaotic advection travelled by fluid particle, the distance (*d*) is written as the product of characteristic dimension ratio (γ), axial distance traversed by a fluid particle (w_4_) and the angle of fluid rotation (θ). Distance d(1) = γ. w_4_. θ . Here the ratio of the distance between each baffle in a baffle pair (w2) and the diameter of the mixer (w1) is the characteristic dimension ratio (γ= w_2_/w_1_). Hence, the mixing time by convection for 1 cycle can be written as t_conv,baffles_(*1*) = γ. w_4_. θ / U, where U is velocity of fluid particle. The velocity relaxation distance can be further equated to the diameter of the mixer by introducing an equilibrium constant (k), w_4_ = (2. *l*/2) + w_3_ = (*l*) + w_3_ = k.w_1_. So, the mixing time by convection for n cycles can be written as t_conv,baffles_(n) = n. γ. w*_4_*. θ / U. In UltRA mixer, the striation length is directly proportional to velocity relaxation distance. Hence, the initial striation length *l_st_* (0) = w_4_. For n cycles, striation length can be written as lst (n)= w_4_ σ ^-n^, where σ is the stretching factor per cycle (ln σ is the corresponding Lyapunov exponent). The diffusion time for n cycles is written as t_diff_(n) ∼ l_st_ 2 / 2D, which inturn can be rewritten as t_diff_(n) ∼ w_4_ 2 σ ^-2n^/2D,where D is the diffusion coefficient. The mixing time t_mix_ is determined by the number of cycles n for which the times scales for convective transport and diffusive mixing are matched, t_conv_(n) = t_diff_(n). i.e, n. γ. w_4_. θ / U = w_4_ 2 σ ^-2n^/2D.^37^

By replacing w_4_ = k.w_1_, n. 2 γ. Θ. σ^-2n^ / k = w_1_.U/D = Pe. Here Pe is the Peclet number. We can observe that both n and 2 γ. Θ. σ^-2n^ / k are non-dimensional. In chaotic mixing, the t_mix_ is equivalent to that of the n cycles of mixing time by convection. t_mix_ ∼ t_conv_(n) ∼ n. γ. w_4_. θ / U. In the limit of large Peclet number, n ∼ *ln*(Pe) (more precisely, n ≈ ln(Pe)/(2 ln σ), with the constant 1/(2 ln σ) absorbed into the prefactor). Therefore, t_mix_ ∼ γ. w_4_. θ / U . *ln* (Pe). By substituting for w_4_, the mixing time for UltRA mixer can be written as t_mix_ ∼ γ. k. w_1_. θ / U . *ln* (Pe) .

## Supporting Information

**Table S1.**
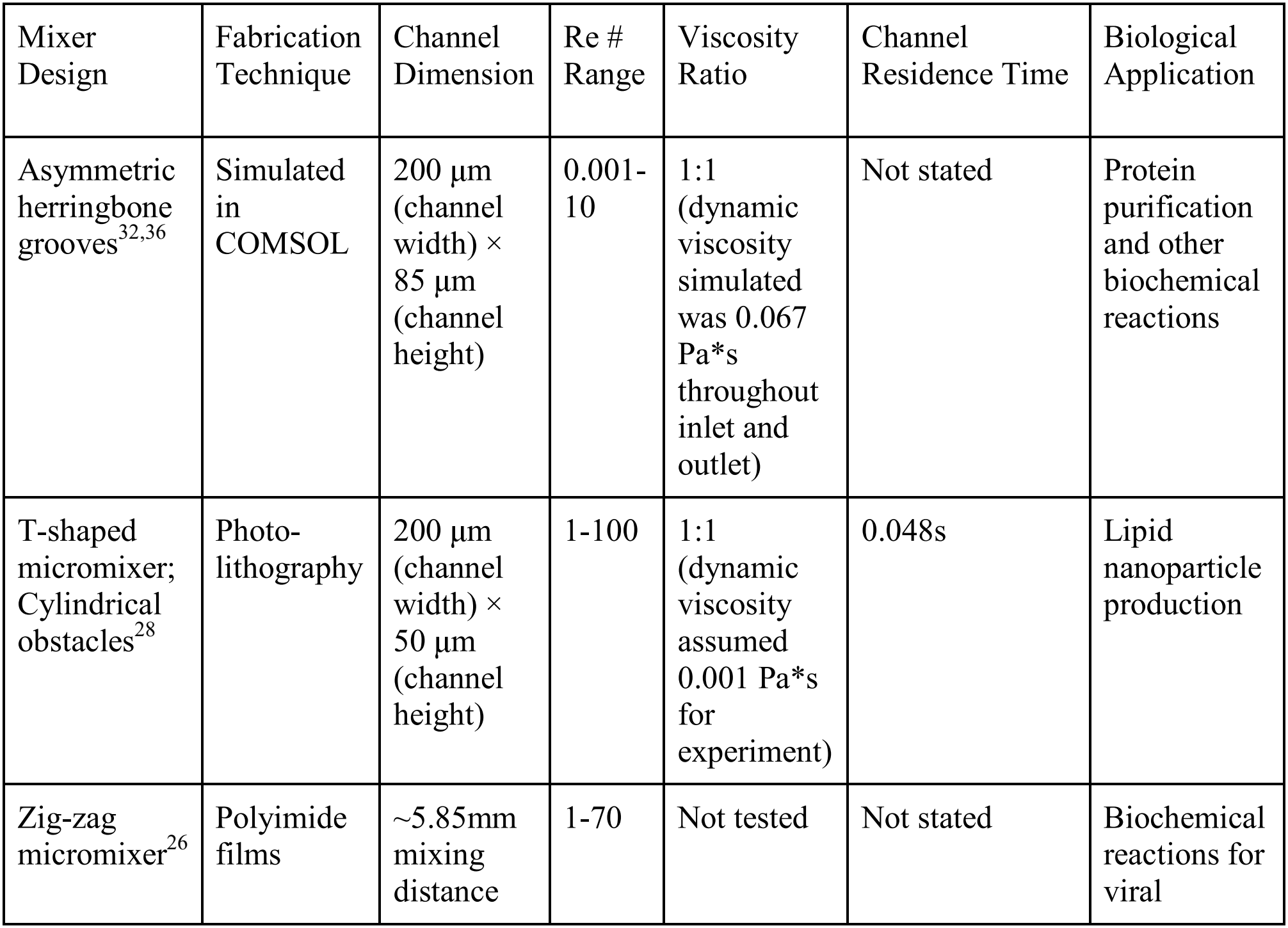
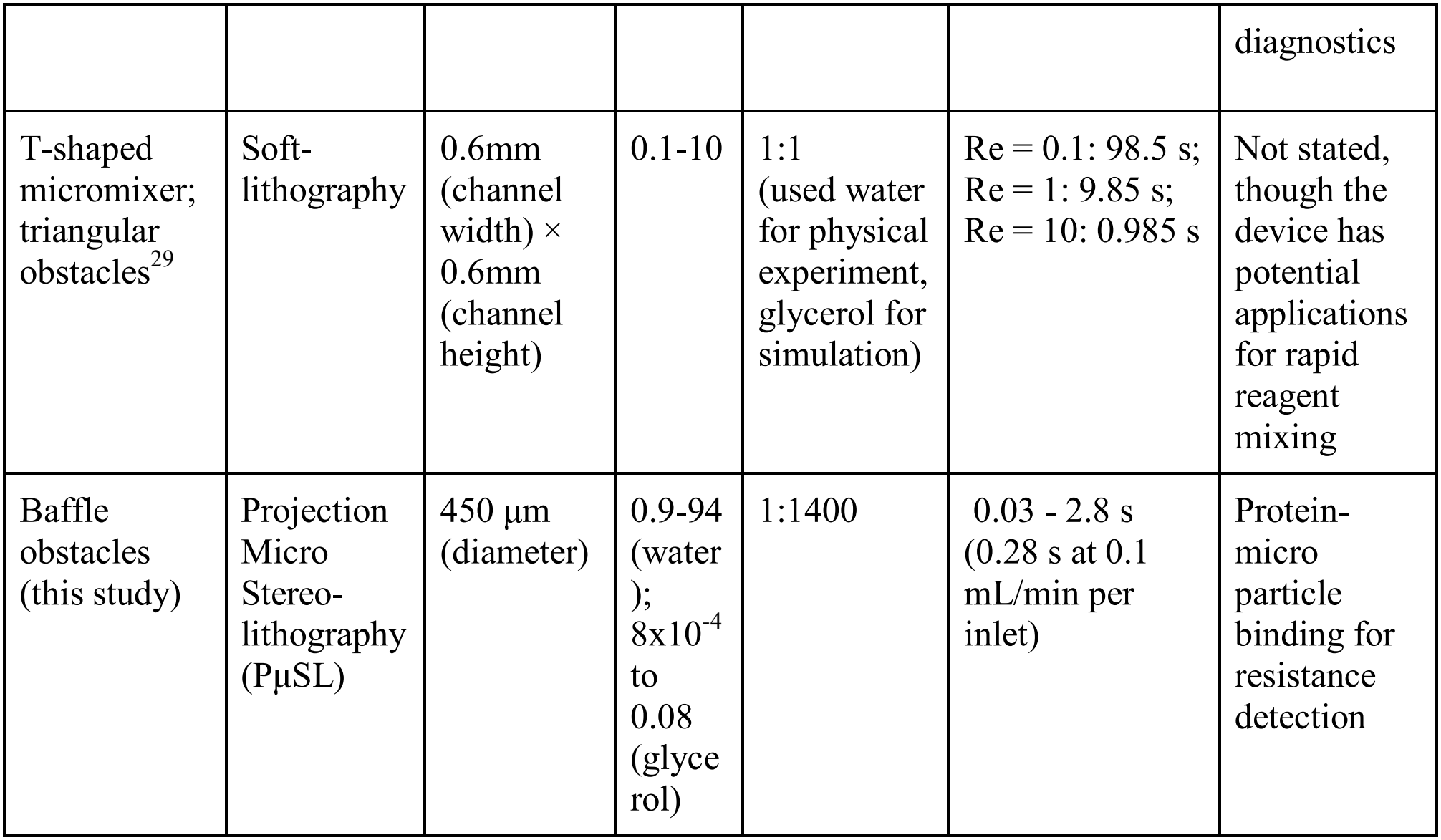
Comparison between representative Passive Micromixers.

| Mixer Design | Fabrication Technique | Channel Dimension | Re # Range | Viscosity Ratio | Channel Residence Time | Biological Application |
|---|---|---|---|---|---|---|
| Asymmetric herringbone grooves<sup>32,36</sup> | Simulated in COMSOL | 200 μm (channel width) × 85 μm (channel height) | 0.001-10 | 1:1 (dynamic viscosity simulated was 0.067 Pa*s throughout inlet and outlet) | Not stated | Protein purification and other biochemical reactions |
| T-shaped micromixer; Cylindrical obstacles<sup>28</sup> | Photo-lithography | 200 μm (channel width) × 50 μm (channel height) | 1-100 | 1:1 (dynamic viscosity assumed 0.001 Pa*s for experiment) | 0.048s | Lipid nanoparticle production |
| Zig-zag micromixer<sup>26</sup> | Polyimide films | ~5.85mm mixing distance | 1-70 | Not tested | Not stated | Biochemical reactions for viral diagnostics |
| T-shaped micromixer; triangular obstacles<sup>29</sup> | Soft-lithography | 0.6mm (channel width) × 0.6mm (channel height) | 0.1-10 | 1:1<br>(used water for physical experiment, glycerol for simulation) | Re = 0.1: 98.5 s;<br>Re = 1: 9.85 s;<br>Re = 10: 0.985 s | Not stated, though the device has potential applications for rapid reagent mixing |
| Baffle obstacles (this study) | Projection Micro Stereo-lithography (PμSL) | 450 μm (diameter) | 0.9-94 (water); 8x10<sup>-4</sup> to 0.08 (glycerol) | 1:1400 | 0.03 - 2.8 s (0.28 s at 0.1 mL/min per inlet) | Protein-micro particle binding for resistance detection |

@5 Baffle Flow Pattern.mp4

**Figure S1**. Video highlighting unique fluctuations of fluid streamlines within UltRA mixers with 5 pairs of evenly-spaced baffles. Between adjacent pairs, it was observed that the fluid appeared to bypass the gaps possibly causing lower mixing efficiency.

VISUAL STUDIO CODE:

https://doi.org/10.5281/zenodo.23982791

**Figure S2**. Visual Studio Code program written for the automatic operation of pumps at controlled flow rates and varying ratios through a series of Arduino boards.

**Figure S3.**
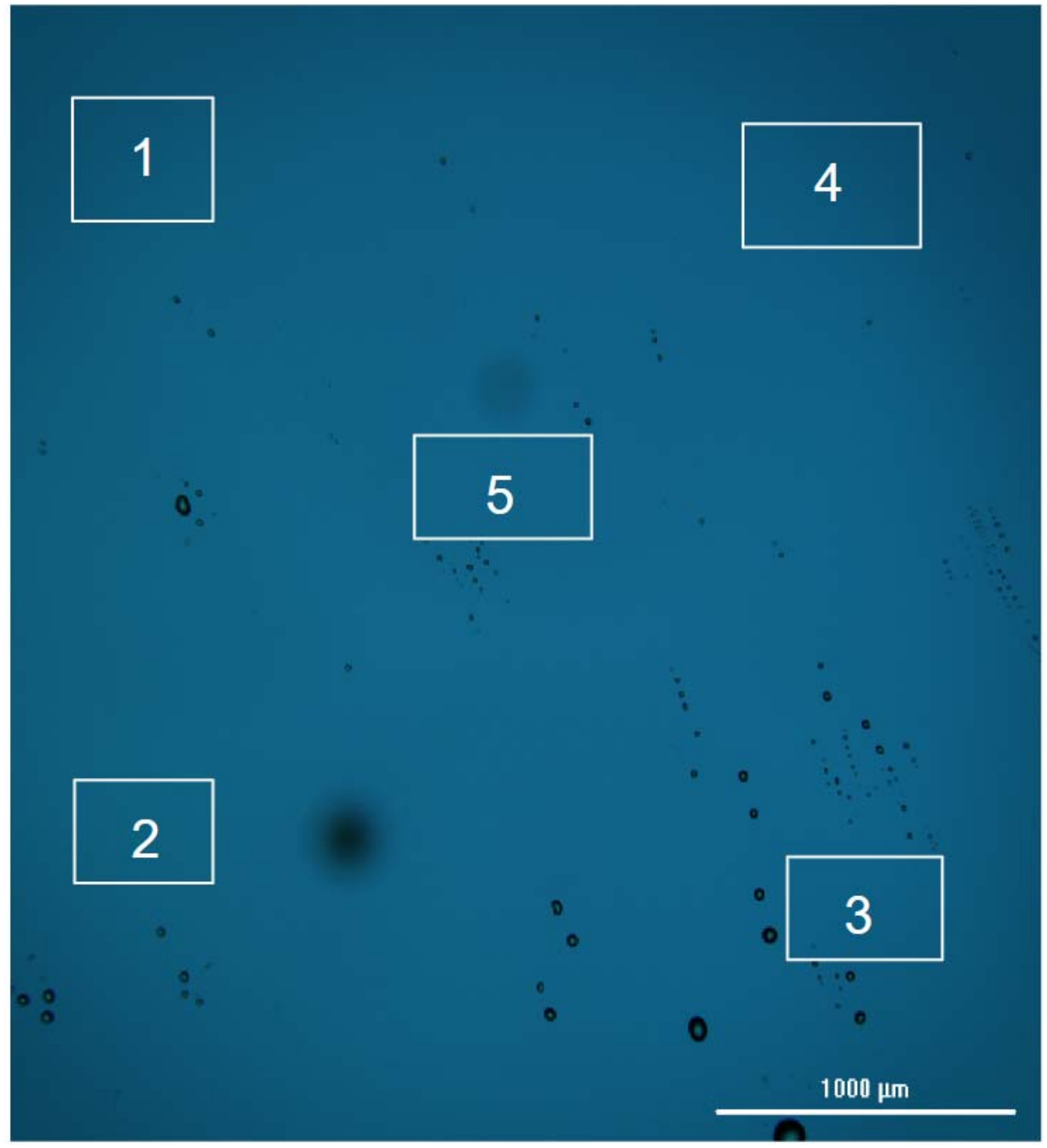
Mixing quality calculated through analysis of pixel intensity within five distinct regions of the well plate bright-field image. Regions of interest were chosen to avoid debris or bubbles present in the image.

## Acknowledgements

Ke Du would like to thank the support from NIH (No. R35GM142763). This work was partly supported by LLNL LDRD 25-SI-006. This work was performed under the auspices of the U.S. Department of Energy by Lawrence Livermore National Laboratory under Contract DE-AC52-07NA27344. This work was assisted by Micro Photonics Inc. for imaging.

## Data Availability Statement

The data that support the findings of this study are available from the corresponding author upon reasonable request.

